# MECOM Gene Network Drives Chemotherapy Resistance in High-Risk Acute Myeloid Leukemia

**DOI:** 10.64898/2026.12.08.772155

**Authors:** Sanjana B. Shah, Travis Fleming, Mateusz Antoszewski, Spencer Shelton, Richard A. Voit, Vijay G. Sankaran

**Affiliations:** Division of Hematology/Oncology, Boston Children’s Hospital, Harvard Medical School, Boston, MA; Division of Pediatric Oncology, Dana-Farber Cancer Institute, Harvard Medical School, Boston, MA; Howard Hughes Medical Institute, Boston, MA; Broad Institute of MIT and Harvard, Cambridge, MA; Division of Pediatric Hematology and Oncology, Children’s Medical Center of Dallas, UT Southwestern Medical Center, Dallas, TX

**Keywords:** MECOM, AML, inv(3) AML, high-risk AML, etoposide, doxorubicin, hematopoiesis, stem cells, chemotherapy resistance, EVI1

## Abstract

Despite recent advances in targeted therapies for acute myeloid leukemia (AML), treatment of relapsed and refractory AML remains a significant challenge. High *MECOM* expression establishes a population of leukemia stem cell-like populations that have increased resistance to chemotherapy in many cases of high-risk AML. Prior data has revealed a *MECOM* associated gene regulatory network that is essential in hematopoietic stem cell self-renewal and function. Here, we investigated the association of this *MECOM* transcriptional network with etoposide and doxorubicin chemoresistance in multiple AML models and found that perturbation of MECOM increased sensitivity to standard chemotherapies independent of cell state changes. We additionally demonstrate that this gene set is enriched in relapsed and refractory primary AML patient samples. These studies highlight a potential avenue to develop more effective therapies targeting chemotherapy-resistant high-risk AML.

## Introduction

AML is a hematologic malignancy that arises from genetic mutations that either block differentiation or promote uncontrolled proliferation of primitive hematopoietic stem or progenitor cells in the bone marrow and afflicts both adult and pediatric patients. Among the characterized genetic mutations, several recurrent chromosomal aberrations have been identified as drivers of AML.^1^ Overexpression or rearrangement of the *Myelodysplasia Syndrome* (*MDS*) and *Ecotropic Virus Integration Site 1* (*EVI1*) *Complex* locus (*MECOM*) oncogene is one such aberration and is associated with particularly poor prognoses in both adult and pediatric AML.^2–5^ Located on chromosome 3q26, *MECOM* encodes three isoforms that have DNA-binding zinc finger domains. The most common of these isoforms encodes the 135 kDa transcriptional regulator protein that is present in most MECOM-rearranged leukemias.^6,7^

MECOM protein products have numerous proposed cellular effects including blocking myeloid differentiation, preventing cellular apoptosis, and inducing cellular quiescence that can contribute to the leukemia phenotype.^8^ These protein products establish a population of quiescent leukemia stem cells that are resistant to chemotherapy, and lead to a more aggressive form of cancer with a poor clinical prognosis.^6–10^

MECOM mutations and chromosomal abnormalities have been identified and are associated with poor prognoses in AML. Specifically, inv(3) or t(3;3) have been shown to be aggressive forms of AML that lead to chemotherapy treatment failure and relapse. ^2,7^ These mutations reposition a *GATA2* enhancer close to *MECOM*, which leads to high levels of transcription of *MECOM*.^11^ Genomic excision of the enhancer restored *MECOM* silencing, and led to AML cell growth inhibition and release of a maturation block to restore differentiation of AML cells. In addition, lentiviral gene therapy for cerebral adrenoleukodystrophy has been associated with insertional activation of *MECOM* and subsequent development of myelodysplastic syndrome or AML.^12^ These data reveal that supraphysiologic expression of *MECOM* is essential for maintenance of these AMLs, but the crucial downstream effectors of *MECOM* are less well characterized. ^6,13^

Emerging data has revealed a *MECOM* associated gene regulatory network that was identified via single cell RNA-sequencing of human hematopoietic stem cells following *MECOM* perturbation. Following disruption of *MECOM*, downregulation of 322 genes and upregulation of 402 genes was observed and further characterized as an essential transcriptional network in the maintenance of hematopoietic stem cell survival. ^6,14^ Strikingly, the same *MECOM* network is also dysregulated in AMLs characterized by *MECOM* overexpression. Additionally, AML patients with enrichment of the *MECOM* gene network have significantly worse event-free and overall survival. These data reveal that this gene regulatory network is essential in normal hematopoiesis and hematopoietic stem cell self-renewal and may represent a therapeutic vulnerability in AML.^6,14^

Here, we sought to investigate the role of *MECOM* in establishing chemotherapy resistance in AML. Two standard-of-care chemotherapies, doxorubicin and etoposide, were evaluated to probe AML chemosensitivity with and without MECOM perturbation. These drugs were selected because they are used as upfront chemotherapy in AML and have distinct mechanisms of action; doxorubicin intercalates DNA, while etoposide forms a topoisomerase II complex that induces a DNA double strand break.^15,16^ The transcriptional network perturbation in the subpopulation of chemotherapy resistant unperturbed cells was additionally established and validated in primary AMLs.

## Methods

### Cell line development and culture

To probe the interaction of *MECOM* with chemosensitivity, we engineered multiple high *MECOM* expressing human AML cell lines by targeting the endogenous *MECOM* locus with a FKBP12^F36V^ degron that enabled rapid and complete MECOM protein degradation upon exposure to the small molecule dTAG, as we have described previously. ^17,18^

MUTZ-3, HNT-34, and OCI-AML-4 patient-derived AML cells were cultured at 37°C in alpha-MEM with 20% FBS, 20% 5637-conditioned media and 1% penicillin/streptomycin. Confluency was maintained between 5e5 and 1.5e6 cells/mL.

UCSD-AML-1 cells were cultured at 37°C in RPMI 1640 with 20% FBS, 1% penicillin/streptomycin and 10 ng/mL GM-CSF. Confluency was maintained between 5e5 and 1.5e6 cells/mL.

### Determining chemotherapy sensitivity

IC_50_ values were determined by treating cells with increasing chemotherapy doses between 0.5 nM to 100 µM. The CellTiter-Glo 2.0 Assay was then used to determine chemosensitivity at 72 hours. The assay determines the number of viable cells that are present following drug treatment. It measures metabolically active cells by quantifying the presence of ATP. Luciferin binds to ATP from viable cells and in the presence of molecular oxygen produces a luminescent output that is directly correlated with the number of viable cells.

### CRISPR/Cas9 Gene Editing

A ribonucleoprotein complex (RNP) was made by combining Cas9 protein and sgRNA, designed to target MECOM (5′-CAAGGTCTGCAAACCTAACA-3′) or the control AAVS1 (′5’-GGGGCCACTAGGGACAGGAT-3′) locus. The RNP was subsequently nucleofected into MUTZ-3 cells using the SF cell line solution and program EO-100 to create temporary pores in the cell membrane to allow entry of the RNP complex.

### Gene editing efficiency

Three days after nucleofection, genomic DNA was harvested using column-based purification and PCR amplification of the *MECOM* locus was performed. Sanger sequencing of the PCR product was then used to determine the editing efficiency.

### Flow cytometry and cell sorting

Flow cytometry was used to evaluate lineage-defining cell surface markers including the subpopulation of self-renewing CD34^+^ cells and differentiated cells in the monocyte lineage that express CD14. Fluorescence-activated cell sorting (FACS) was used to isolate the CD34^+^ subpopulation. Magnetic cell sorting was additionally conducted using the EasySep Human CD34 Positive Selection Kit II.

### Annexin V apoptosis staining

After the indicated treatment, cells were washed with PBS containing 2% FBS. Cells were then suspended in Annexin V binding buffer at a concentration of 1e6 cells/mL. 5 μL of Annexin V was added to 100 μL of cell solution. Cells were then analyzed by flow cytometry after 400 μL of Annexin V binding buffer was added to the solution.

### RT-qPCR

Primers were developed using NCBI-Primer Blast. RNA was then isolated from the samples using RNeasy micro kit. RNA quality and quantity was checked using Nanodrop. cDNA was then made with the iScript cDNA kit following the manufacturer’s instructions. The cDNA was then analyzed by qPCR using SYBR green incorporation to quantify the amount of the indicated products.

### Bulk RNA sequencing

The SmartSeq2 protocol was utilized for bulk RNA sequencing with ∼1000 cells in 5 μL of buffer. This was conducted with 2x38 bp paired-end sequencing using Illumina Nextseq.

FASTQ files were then aligned to the hg38 reference genome. Using Samtools, sam files were then converted to bam files. FeatureCounts was used to generate count tables from bam files, and then differential gene expression analysis was conducted using DESeq2. Data was visualized with ggplot.

### Gene set enrichment analyses

Gene set enrichment analyses (GSEA) were conducted using GSEApy. GSEA prerank was used (gene sets determined by MUTZ-3, UCSD-AML-1, and HNT-34 cells treated with DMSO vs. dTAG, pvalue < 0.05, and log2foldchange >1).

### Primary AML Data Analyses

Primary AML patient samples from Beat Acute Myeloid Leukemia (BEAT AML) cohort (https://www.cbioportal.org/study/summary?id=aml_ohsu_2018)^8^ were analyzed with GSEA desktop using gene sets determined by MUTZ-3, UCSD-AML-1, and HNT-34 cells treated with DMSO vs. dTAG with pvalue <0.05 and log2foldchange >1.

### Statistical Analyses

For flow cytometry, differences in two treatment groups at a single timepoint were determined with an unpaired two-tailed t-test with Welch’s correction. For more than two treatment groups at a single timepoint, a one-way analysis of variance (ANOVA) with Tukey’s post hoc multiple comparisons test was conducted. For multiple treatment groups at multiple time points, a two-way repeated-measures ANOVA with Geisser-Greenhouse correction followed by Sidak’s multiple comparisons test was performed. All cell viability curves were fit using nonlinear regression with a four-parameter logistic model. IC_50_ values were then compared between conditions with statistical significance defined by non-overlapping 95% confidence intervals of log (IC_50_). Statistical analyses were performed using Prism 10.6.1.

## Results

### MECOM degradation decreases leukemic stem cell population

To investigate the functional role *MECOM* plays in maintaining leukemic stem cells, we sought to develop a tractable model to perturb *MECOM*. MUTZ-3, an inv(3) AML cell line, was the primary system used as it can expand indefinitely and has a subpopulation of CD34^+^ progenitors that can indefinitely self-renew or differentiate into CD14^+^ monocyte-like blasts.^19^

MUTZ-3 AML cells exist in three cell states of differentiation that can be discriminated by flow cytometry including stem cells (CD34^+^), intermediate cells (CD34^-^ CD14^-^), and mature cells with markers of monocytic differentiation (CD14^+^) (**Fig. 1A**). To determine the effect of *MECOM* perturbation on differentiation status of MUTZ-3 cells, we performed CRISPR/Cas9 editing via nucleofection of ribonucleoprotein complexes (RNP) targeting *MECOM* or control *AAVS1* locus. Similar to our prior observations ^6^, we found that *MECOM* editing leads to a progressive loss of CD34^+^ progenitors (**Fig. 1B**).

**Figure 1.**
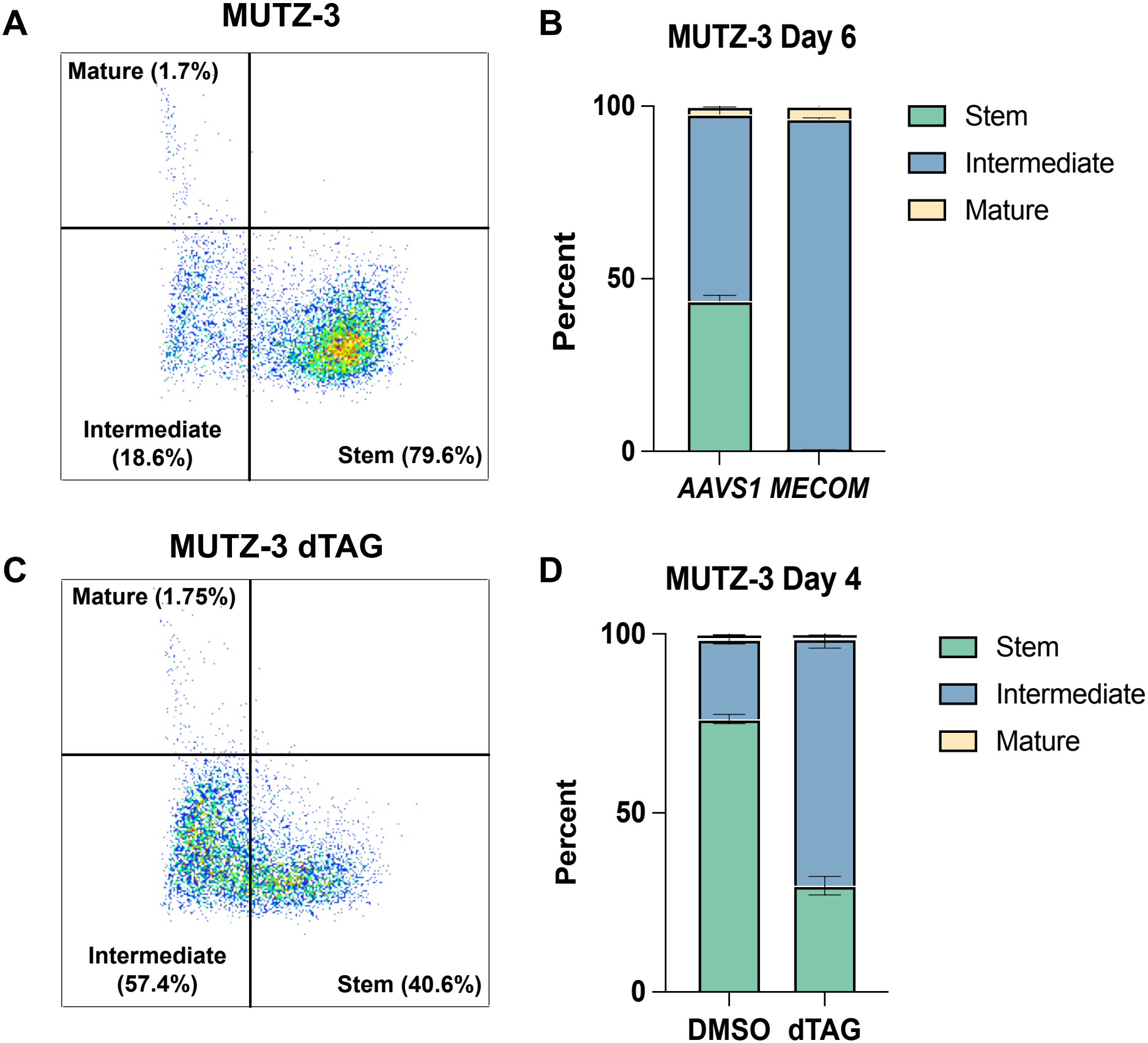
MECOM is essential for stem cell renewal and function in MUTZ-3 AML cells. **(A.**) MUTZ-3 AML cells exist in three cells states (stem, intermediate, and mature) (**B.**) *MECOM* editing leads to loss of CD34^+^ progenitors (n=3) (**C-D.**). MECOM protein degradation promotes differentiation of CD34^+^ stem cell into CD34^-^ intermediate cells (n=3).

Given the time lag between CRISPR treatment and downstream functional consequences and the heterogeneity of CRISPR editing in a bulk population, we sought to design a system to enable rapid and synchronous degradation of the MECOM protein. To do so, we engineered a stable MUTZ-3 AML cell line by targeting HA-FKBP12^F36V^-T2A-GFP to the C-terminus of the endogenous *MECOM* locus by AAV-mediated homologous recombination, as we have reported previously.^14^ Proteins tagged with FKBP12^F36V^ can be rapidly and fully degraded by exposure to the small molecule dTAG. Treatment with 500 nM dTAG resulted in rapid and synchronous MECOM protein degradation. 96 hours after synchronous MECOM degradation, we observed a decrease in the CD34^+^ progenitor population in MUTZ-3 as determined by flow cytometry (**Fig 1C-D**). These results reveal the successful generation of a tractable model of *MECOM* AML that enables precise temporal control of MECOM protein levels.

### Etoposide selectively kills mature AML cells while doxorubicin selectively kills stem cells

We then sought to characterize the impact of chemotherapy treatment on the differentiation status of MUTZ-3 AML cells using the clinically relevant chemotherapy drugs, etoposide and doxorubicin. To do so, we treated MUTZ-3 cells with increasing concentrations of each drug and measured cell survival using a luminescent viability dye. This enabled calculation of IC_50_ values for each tested compound.

Treatment with etoposide at the IC_50_ concentration increased the CD34^+^ population in MUTZ-3 cells from 59.5% to 67% compared to the control (p < 0.05, n=3, **Fig 2A**), indicating selective sensitivity of the more differentiated CD34^-^ MUTZ-3 cells to etoposide. To further explore the mechanism of differential sensitivity among the three cell states, relative rates of apoptosis were then determined. CD34^+^ MUTZ-3 leukemic stem cell-like populations were less likely to undergo apoptosis following etoposide IC_50_ treatment (5.5%, n=3) compared to more differentiated CD14^+^ cells (60.6%, n=3), These results demonstrate one mechanism by which treatment with etoposide enriches for leukemic stem cell-like populations (**Fig 2B**). To further quantify the differential etoposide toxicity between stem cell-like and mature AML cells, we determined differential IC_50_ values of CD34^+^ and CD34^-^ MUTZ-3 cells. A 1.5-fold (p <0.05) higher etoposide IC_50_ was seen in the CD34^+^ stem cell population increasing from 98 nM (95% CI 79 nM to 120 nM) to 150 nM (95% CI 130 nM to 160 nM) (**Fig 2C-D**). This increased IC_50_ concentration of CD34^+^ MUTZ-3 cells provides further evidence that the MECOM-high leukemic stem cell-like populations are more resistant to cytotoxicity from etoposide.

**Figure 2.**
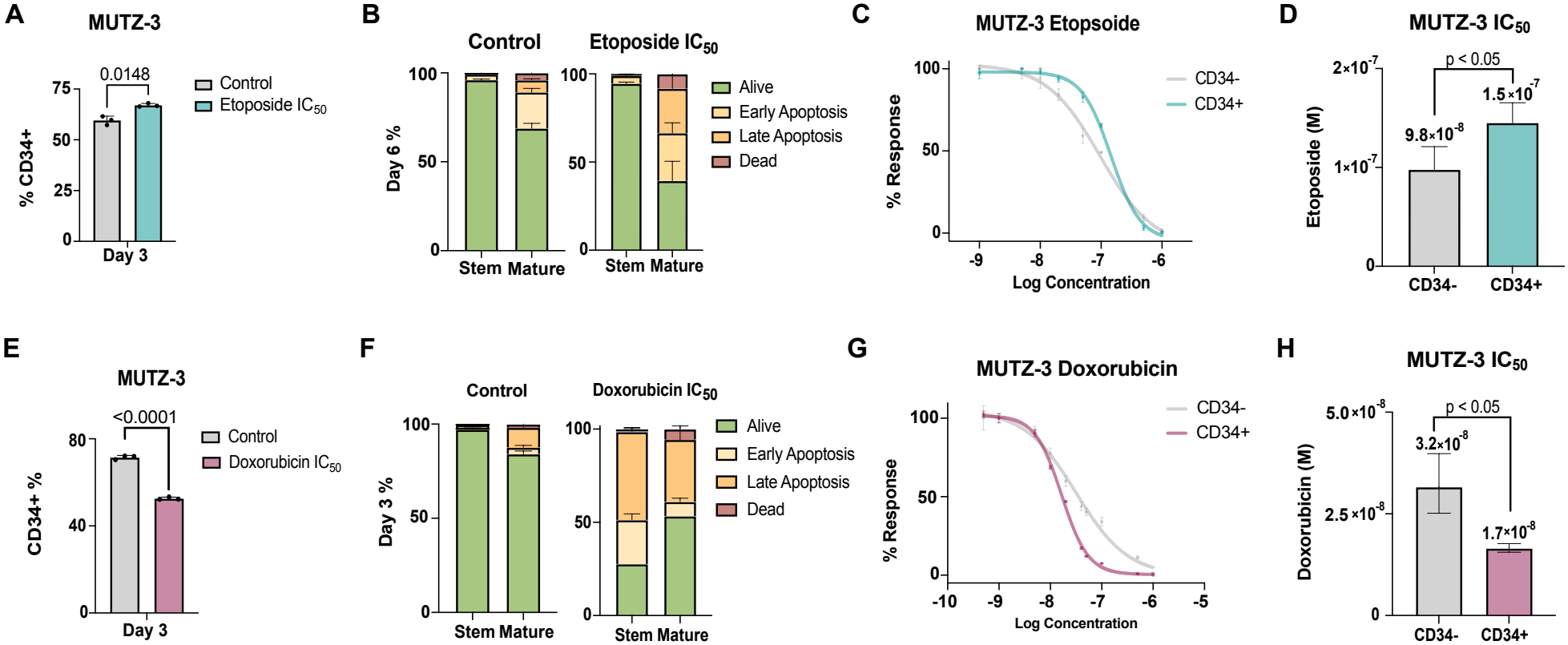
Opposite immunophenotypic effect of etoposide and doxorubicin on MUTZ-3 differentiation. (**A.**) Three days of etoposide treatment at the IC_50_ concentration enriches for CD34^+^ progenitors (n=3, differences between treatment groups was assessed using an unpaired two-tailed t-test with Welch’s correction) (**B.**) Annexin-V staining following etoposide IC_50_ treatment of MUTZ-3 cells shows that mature CD14^+^ cells undergo increased apoptosis (n=3) (**C-D.**) Etoposide IC_50_ concentration of CD34^+^ MUTZ-3 cells is 1.5 fold higher than that of CD34^-^ MUTZ-3 cells (n=3, cell viability curves were fit using nonlinear regression with a four-parameter logistic model and IC_50_ values were compared between conditions with statistical significance defined by non-overlapping 95% confidence intervals) (**E.**) Three days of doxorubicin treatment at the IC_50_ concentration decreases CD34^+^ progenitors (n=3, differences between treatment groups was assessed using an unpaired two-tailed t-test with Welch’s correction) (**F.**) Annexin-V staining following doxorubicin IC_50_ treatment of MUTZ-3 cells shows that CD34^+^ stem cells undergo increased apoptosis (n=3) (**G-H.**) Doxorubicin IC_50_ of CD34^+^ MUTZ-3 cells is 1.9 fold higher than that of CD34^-^ MUTZ-3 cells (n=3, cell viability curves were fit using nonlinear regression with a four-parameter logistic model and IC_50_ values were compared between conditions with statistical significance defined by non-overlapping 95% confidence intervals).

Intriguingly, a similar selective toxicity of mature AML cells was not seen with doxorubicin treatment. Instead, a decrease in the CD34^+^ population by 19% was seen with doxorubicin IC_50_ treatment (p<0.05, n=3, **Fig 2E**). Evaluation of apoptosis revealed that CD34^+^ MUTZ-3 stem undergo increased apoptosis with doxorubicin IC_50_ treatment compared to mature (CD14^+^) cells (n=3) (**Fig 2F**). This selective toxicity for CD34^+^ cells was again seen upon determining IC_50_ values for CD34^+^ and CD34^-^ sorted MUTZ-3 cells. The CD34^-^ cell population had an IC_50_ concentration that is 1.9 fold (p<0.05) higher than that of the CD34^+^ cell population increasing from 17 nM (95% CI, 15.5 nM to 18 nM) to 32 nM (95% CI, 25 nM to 40 nM) (**Fig 2G-H**).

Together, these findings demonstrate that etoposide enriches for the CD34^+^ subpopulation of cells by selectively killing the more differentiated cells, but doxorubicin treatment enriches for the more differentiated CD34^-^ subpopulation by selective killing of stem cell-like cells.

### Etoposide enriches for CD34^+^ stem cells which is reversed with MECOM perturbation

Next, we sought to determine the functional impact that MECOM plays in mediating this differential chemosensitivity. To extend our data showing that MUTZ-3 cells treated with etoposide led to an enrichment of CD34^+^ stem cells, we examined chemotherapy effects in the context of MECOM perturbations using both *MECOM* gene editing and MECOM protein degradation.

First, MUTZ-3 cells were treated with the IC_50_ concentration of etoposide, and an enrichment of the CD34^+^ progenitor population by 18% (n=3, p<0.05) was seen on day 7 of etoposide IC_50_ treatment (**Fig 3A**), consistent with prior results. On day 5 of etoposide treatment, these cells were edited using CRISPR/Cas9 via nucleofection of RNP complexes targeting the *MECOM* or control *AAVS1* locus. Due to the time lag between editing and functional consequences, on day 7 of etoposide treatment (day 3 of editing), the CD34^+^ progenitor population was enriched. In contrast, by day 12 of drug treatment (day 7 of editing), the downstream functional consequences of *MECOM* editing had occurred, leading to a drastic decrease in the CD34^+^ progenitor population that was not seen in the control *AAVS1* sample (p<0.05, n=3). These results demonstrated that the enrichment that occurs in the CD34^+^ stem cell-like population can be reversed with *MECOM* editing and provide initial evidence that chemoresistant leukemic stem cell-like populations can be sensitized to chemotherapy by MECOM perturbation.

**Figure 3.**
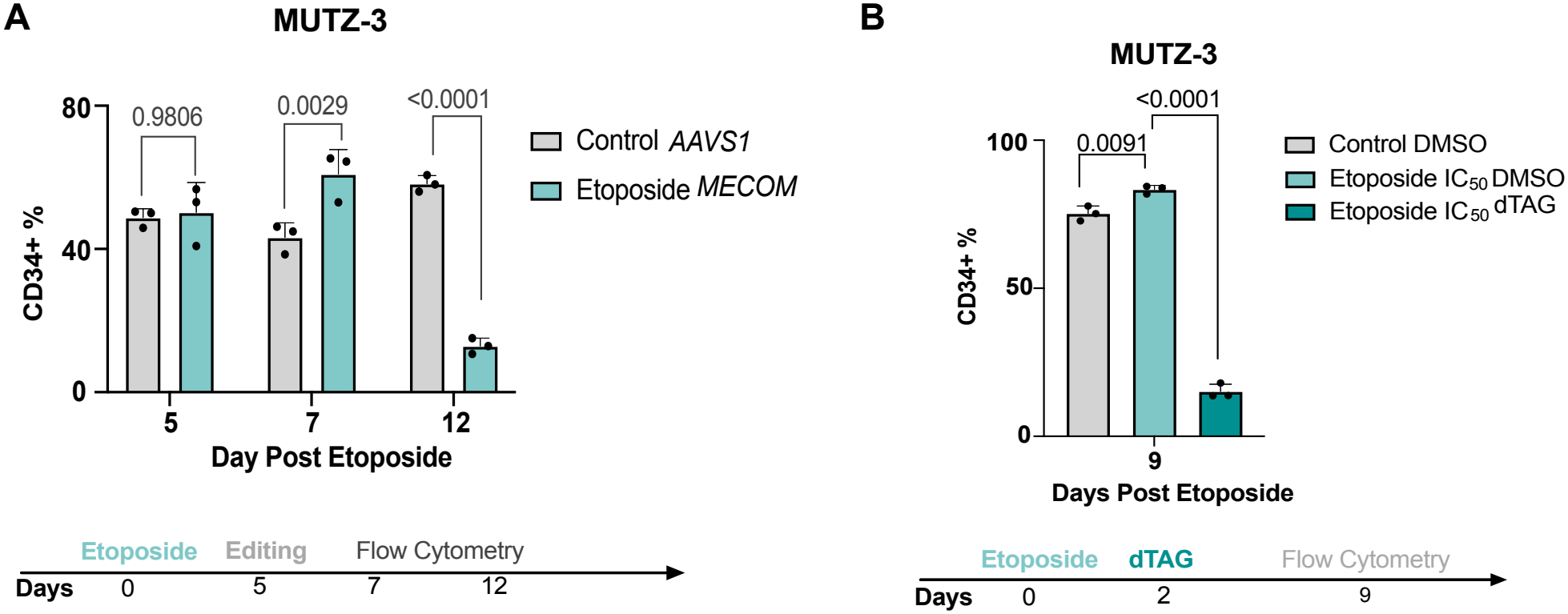
Leukemic stem cells are sensitized to etoposide by MECOM perturbation. (**A.**) *MECOM* editing reduces the CD34^+^ MUTZ-3 progenitor population that is enriched by exposure to etoposide (n=3, statistical significance assessed by two-way repeated-measures ANOVA with Geisser-Greenhouse correction followed by Sidak’s multiple comparisons test for post hoc pairwise comparisons) (**B**). MECOM protein degron degradation reduces the CD34^+^ MUTZ-3 stem cell population that is enriched by etoposide treatment (n=3, differences between treatment groups was assessed by a one-way ANOVA with Tukey’s post hoc multiple comparisons test).

To enable more rapid and synchronous depletion of MECOM protein, we subsequently validated these findings using the MECOM degron system. MUTZ-3 cells were treated with the etoposide IC_50_ concentration. An enrichment of the CD34^+^ progenitor population was seen by 8% on day 9 (p<0.05, n=3). On day 2 of etoposide treatment, these MUTZ-3 cells were treated with 500 nM dTAG to degrade MECOM. By day 9, the enriched CD34^+^ progenitor population had been ablated by MECOM degradation (**Fig 3B**).

### MECOM degradation sensitizes AML cells to etoposide and doxorubicin

Despite differences in phenotypic responses to IC_50_ treatment with etoposide and doxorubicin, we were next interested in investigating whether MECOM degradation could sensitize MUTZ-3 AML cells to etoposide and doxorubicin.

MUTZ-3 AML cells were first treated with 500 nM dTAG to induce MECOM degradation or 500 nM DMSO control. At 72 hours, phenotypes were verified with flow cytometry to check for CD34^+^ stem cell ablation. To quantify the impact of MECOM loss on chemosensitivity, cell viability was then evaluated by CellTiter-Glo after treating with increasing concentrations of etoposide ranging from 50 pM to 10 µM. There was a 2.2-fold decrease in the MUTZ-3 IC_50_ with 500 nM dTAG MECOM degradation (110 nM, 95% CI 97 nM to 120 nM) compared to the control (240 nM, 95% CI 210 nM to 270 nM) (**Fig 4A-B**), demonstrating the MECOM loss sensitizes MUTZ-3 cells to etoposide.

**Figure 4.**
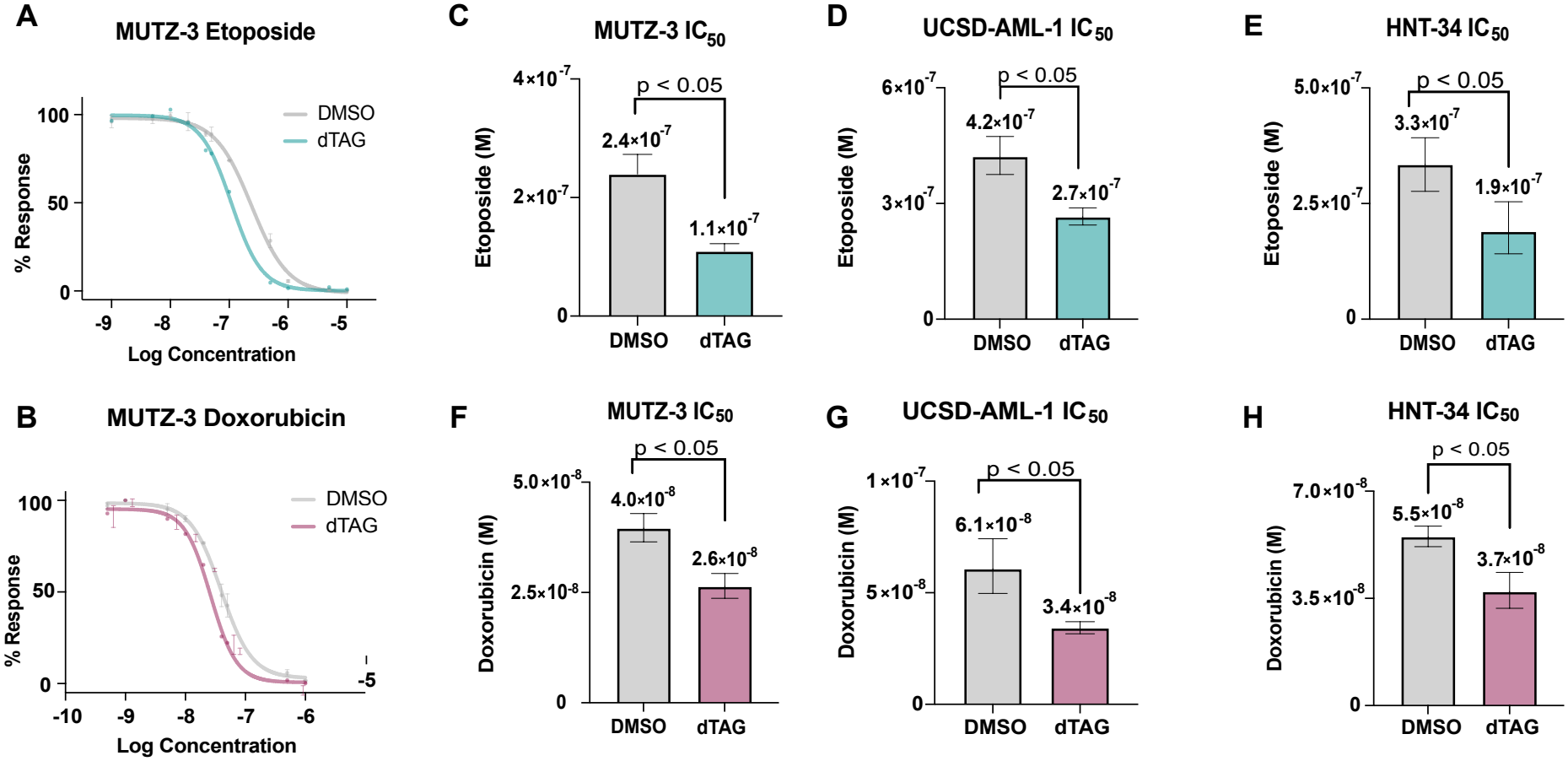
MECOM degradation sensitizes inv(3) AML to etoposide and doxorubicin. (**A-B.**) MUTZ-3 AML cell viability curves treated with etoposide (**A.**) or doxorubicin (**B**.) and either 500 nM dTAG for MECOM degradation or DMSO (n=3, curves were fit using nonlinear regression with a four-parameter logistic model) (**C-E**.) Etoposide IC_50_ values with and without 500 nM dTAG for MECOM degradation in three cell lines (MUTZ-3, UCSD-AML-1, and HNT-34, n=3) with statistical significance assessed by non-overlapping 95% confidence intervals of log (IC_50_) (**F-H**.) Doxorubicin IC_50_ values with and without 500 nM dTAG for MECOM degradation in three cell lines (MUTZ-3, UCSD-AML-1, and HNT-34, n=3) with statistical significance assessed by non-overlapping 95% confidence intervals of log (IC_50_).

To confirm the broad relevance of these findings, we performed similar cell viability assays in additional AML cells lines with MECOM aberrations including UCSD-AML-1 [*inv*(3)], and HNT-34 [t(3;3)(q21;q26.2)]. Consistent with what we observed in MUTZ-3 cells, in UCSD-AML-1, a 1.6-fold decrease in IC_50_ was observed following MECOM degradation (270 nM, 95% CI 240 nM to 290 nM) compared to the control (420 nM, 95% CI 380 nM to 470 nM) (**Fig 4C**). This effect was also conserved in HNT-34 cells with a 1.7-fold decrease in IC_50_ concentration after MECOM degradation (190 nM, 95% CI 140 nM to 250 nM) compared to the control (330 nM, 95% 270 nM to 390 nM) (**Fig 4D**). Additionally, etoposide treatment after MECOM degradation resulted in a greater decrease in cell number than etoposide treatment in MECOM proficient cells (**Supplemental Fig 1A**).

Having shown that etoposide selectively kills CD34^-^ MUTZ-3 cells and that MECOM disruption sensitizes cells to etoposide treatment, we next wondered what impact MECOM degradation has on sensitivity to doxorubicin since doxorubicin treatment was shown to more potently kill CD34+ MUTZ-3 cells. Interestingly, we observed similar chemosensitization to doxorubicin treatment following MECOM degradation. There was a 1.5-fold decrease in the doxorubicin IC_50_ with MECOM degradation (26 nM, 95% CI 24 nM to 29 nM) compared to the control (40 nM, 95% CI 36 nM to 43 nM) in MUTZ-3 cells (**Fig 4E-F**). Similarly, in UCSD-AML-1 cells, we observed a 1.8-fold decrease in doxorubicin IC_50_ after MECOM degradation (34 nM, 95% CI 32 nM to 37 nM) compared to the control (61 nM, 95% CI 50 nM to 74 nM) (**Fig 4G**). This effect was also conserved in the HNT-34 cells with a 1.5-fold decrease in IC_50_ concentration after MECOM degradation (37 nM, 95% CI 44 nM to 32 nM) compared to the control (55 nM, 95% 52 nM to 59 nM) (**Fig 4H**). As with etoposide treatment, doxorubicin treatment after MECOM degradation decreased the cell count more than doxorubicin treatment alone (**Supplemental Fig 1B**).

These data suggest that MECOM perturbation sensitizes MECOM-high AML cells to etoposide and doxorubicin despite the observed phenotypic differences in cell states with each chemotherapy treatment. Interestingly, these findings were not reproduced in MLL:ENL fusion AML cells lines (OCI-AML-4) suggesting that this sensitization primarily is seen in MECOM rearranged AML cell lines (**Supplement Fig 1C-D**).

Two additional chemotherapies, cytarabine and venetoclax, did not demonstrate similar effects of significant immunophenotypic changes in MUTZ-3. There was additionally no difference in cytarabine and venetoclax IC_50_ in MUTZ-3 with MECOM degradation. This suggests that the chemosensitization observed with MECOM degradation is specific to etoposide and doxorubicin (**Supplement Fig 2**).

### Etoposide and doxorubicin treated *inv(3)* AML cells show reversal of the *MECOM* network after MECOM degradation

While immunophenotypes differed, MECOM perturbation sensitized MECOM-high AML cells to both etoposide and doxorubicin treatment, suggesting that the mechanism of sensitization may be further explained transcriptionally instead of by cell state.

To examine the transcriptional signatures associated with chemotherapy treatment and MECOM degradation, we performed bulk RNA sequencing of CD34^+^ MUTZ-3 cells.

Results of RT-qPCR showed increased expression of a leukemic stem-cell like restricted gene, *KIAA0125*, after 24 hours of chemotherapy treatment followed by reduced expression after concurrent dTAG treatment for an additional 24 hours, indicating that transcriptional changes following dTAG treatment had begun at this timepoint (**Supplemental Fig 3A**). Applying this timeline, we then identified a *MECOM* repressed gene set following MECOM degradation that was then evaluated for enrichment with chemotherapy treatment and MECOM perturbation (**Fig 5A**). As we have shown previously^6^, the *MECOM* gene network is essential for physiologic and leukemic stem cell self-renewal. We focused specifically on genes that are upregulated after MECOM degradation in each cell line (**Fig 5B**) as these MECOM-suppressed genes are responsible for driving differentiation following MECOM loss. We sought to define the altered expression pattern of this gene set following etoposide or doxorubicin treatment.

**Figure 5.**
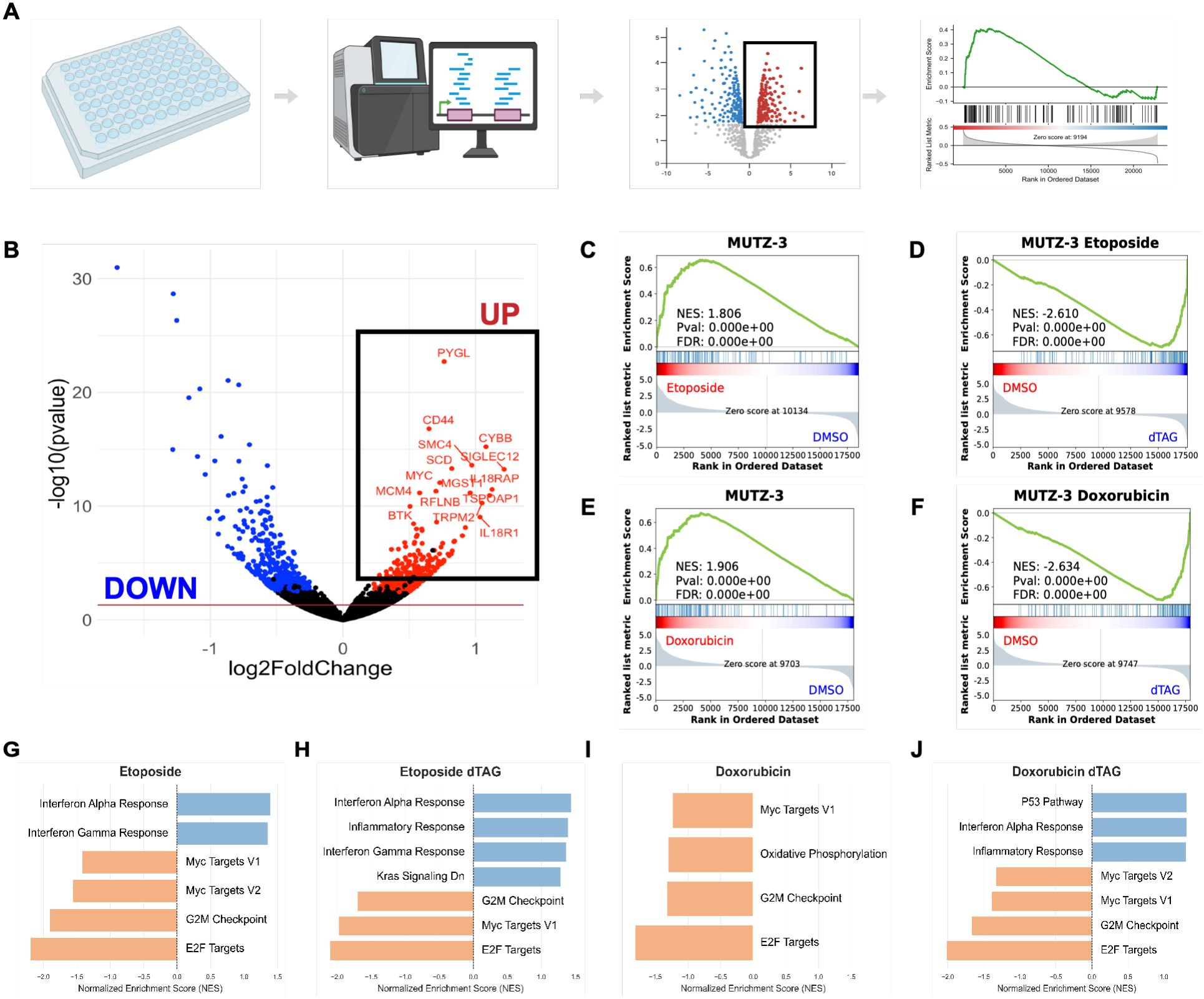
Reversal of MECOM network enrichment with etoposide and doxorubicin treatment. (**A.**) Schematic of the experimental study design: CD34+ MUTZ-3 cells were treated with chemotherapy and either dTAG or DMSO for MECOM perturbation (n=3), bulk RNA sequencing was performed after 24 hours of chemotherapy treatment and subsequent 24 hours of MECOM perturbation, a differential gene set for MECOM perturbation was identified (pvalue < 0.05 and log2foldchange >1), and the identified gene set was evaluated for enrichment in additional experimental conditions with chemotherapy treatments and either dTAG or DMSO for MECOM perturbation (created using Biorender.com) (**B.**) Representative volcano plot of gene expression changes that occur 24 hours after MECOM degradation (**C-D.**) GSEA plots of MUTZ-3 cells treated with etoposide and either 500 nM DMSO or dTAG (**E-F.**) GSEA plots of MUTZ-3 cells treated with doxorubicin and either 500 nM DMSO or dTAG (**G-H.**) Differentially enriched gene sets of etoposide treated MUTZ-3 cells with and without MECOM degradation (**I-J.**) Differentially enriched gene sets of doxorubicin treated MUTZ-3 cells with and without MECOM degradation.

In MUTZ-3 cells, we observed significant enrichment of the *MECOM* gene network following treatment with etoposide (NES =1.81, p <0.001) and doxorubicin (NES=1.91, p <0.001). These results suggest that treatment with both chemotherapies induces a pro-differentiation transcriptional signature. For doxorubicin treatment, this is consistent with the enrichment of differentiated cells that was seen. Surprisingly, we saw a similar transcriptional enrichment of pro-differentiation genes following etoposide treatment despite immunophenotypic evidence that etoposide selectively kills more differentiated cells. These observations highlight the importance of examining the transcriptional impacts of chemotherapies on differentiation. To further explore these findings, we performed RNA sequencing of CD34^+^ MUTZ-3 cells following chemotherapy treatment with concurrent MECOM degradation. We found that MECOM loss further enriches for our pro-differentiation transcriptional signature after both etoposide (NES = -2.610, p<0.001) and doxorubicin treatment (NES= -2.634, p<0.001) (**Fig 5C-F**). In the context of our prior observations that MECOM degradation sensitizes MUTZ-3 cells to chemotherapy, this result further supports the model whereby the modest induction of MECOM network genes by etoposide and doxorubicin is insufficient to force terminal differentiation and drug susceptibility, but concurrent MECOM loss potentiates the pro-differentiation signals of doxorubicin and etoposide, leading to increased drug sensitivity. These results emphasize the need for the development of specific MECOM targeting therapies, which we expect would synergize with currently used chemotherapies, particularly in eradicating the more chemoresistant stem cell-like populations.

We observed similar trends in UCSD-AML-1 and HNT-34 cells (**Supplemental Fig 3D-K**). Hallmark analyses of etoposide treatment and either dTAG or DMSO treatment showed upregulated pathways including interferon alpha and interferon gamma while downregulated pathways included E2F targets, G2M checkpoint, and MYC targets (**Fig 5G-H**). Similar hallmark pathways were downregulated with doxorubicin treatment and either dTAG or DMSO treatment. Notable downregulated pathways include E2F targets, G2M checkpoint, and MYC targets (**Fig 5I-J**). These results provide further evidence that MECOM degradation potentiates the pro-differentiation gene expression changes observed with etoposide or doxorubicin treatment.

PCA plots of chemotherapies treated with 500 nM DMSO or dTAG showed clustering of etoposide and doxorubicin when plotted alongside control, cytarabine, and venetoclax conditions, further suggesting that MECOM perturbation may be operating through similar pathways or targets that is unique to etoposide and doxorubicin (**Supplemental Fig 3B-C**).

### *MECOM* activity is enhanced in primary AML samples at relapse and in refractory response

To determine the relevance of this *MECOM* gene set in primary AMLs, we evaluated RNA sequencing data from adult patients in the BEAT-AML data set using the *MECOM* repressed gene set determined experimentally in MUTZ-3 cells following MECOM degradation. We compared samples at diagnosis (n=450) and relapse (n=37) and found depletion of the *MECOM* gene network in relapsed samples compared to diagnostic samples (NES = 1.9, p <0.001) (**Fig 6A**), indicating a more primitive transcriptional signature. We observed similar depletion trends in BEAT-AML of gene sets identified in UCSD-AML-1 and HNT-34 cells (**Supplemental Fig 4**). We additionally examined diagnostic samples from patients that were later found to have a complete (n=220) or refractory (n=103) response to first-line chemotherapy and found a depletion of the *MECOM* gene network in patients with a refractory response (NES = 1.7, p <0.002) (**Fig 6B**). Importantly, these analyses from diagnostic samples showed depletion of MECOM suppressed genes indicating higher MECOM activity and a more primitive transcriptional state.

**Figure 6.**
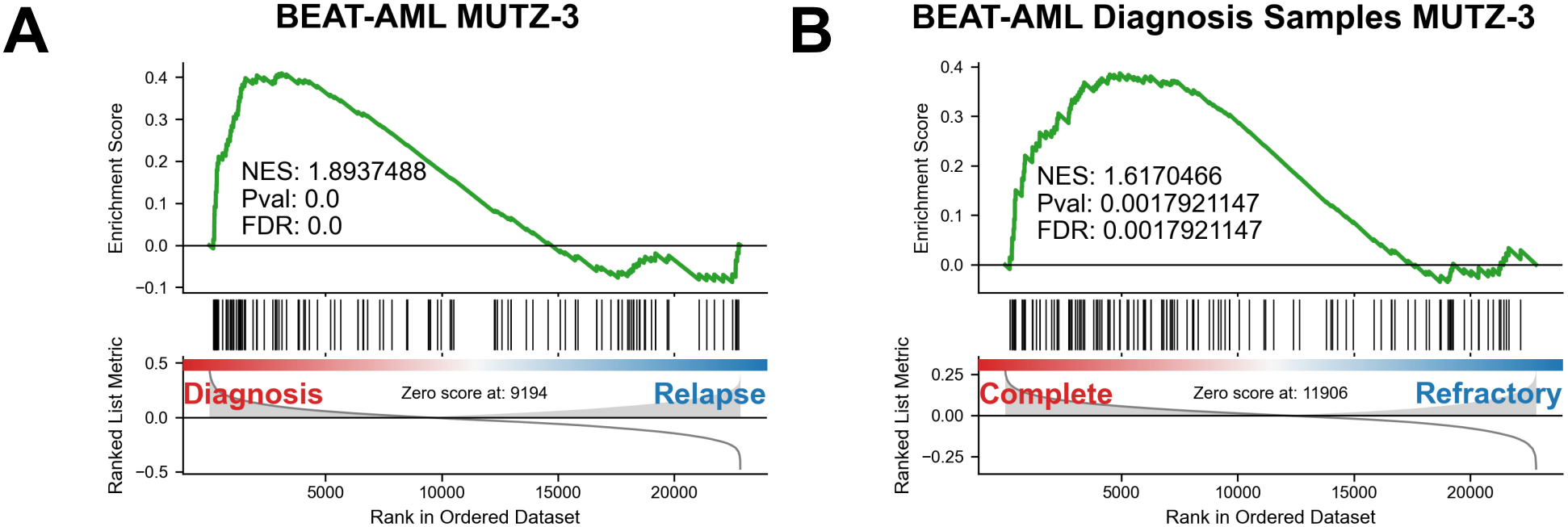
MECOM repression of pro-differentiation genes is enriched in relapsed and refractory AML. (**A.**) Gene set enrichment analysis of the MECOM repressed gene network in BEAT-AML patient samples at diagnosis and relapse (**B.**) Gene set enrichment analysis of the MECOM repressed gene network in BEAT-AML patient samples at diagnosis with complete response and refractory response to induction treatment.

## Discussion

There is a critical need to more deeply investigate the molecular mechanisms underlying chemotherapy resistance in high-risk AML to overcome this enormous challenge. Overexpression of *MECOM* is associated with treatment failure and relapse and exemplifies a key driver of such resistance to understand, but the mechanism of this remains poorly understood. Here, we demonstrate that *MECOM* perturbation across three AML cell lines with high *MECOM* expression leads to chemosensitization irrespective of cell state changes. This suggests resistance is likely occurring at a transcriptional level. Our prior data has demonstrated that the *MECOM* gene network is implicated in stem cell renewal and function.^6,14^ We show that similarly, a gene network of *MECOM* repressed genes is enriched with chemotherapy and subsequent MECOM perturbation. Most importantly, this gene network is associated with primary AML samples that relapse or are refractory to first-line treatment. Specifically, even in diagnostic samples, this gene network was seen to be depleted in patients who later had refractory responses to induction treatment compared to patients who had a complete response. This was analzyed across the BEAT-AML cohort, even across samples that are not *MECOM*-high AMLs, suggesting that this *MECOM* network may provide key insights into chemoresistance that is more broadly applicable to AMLs with poorer prognoses.

We have recently further characterized the function of MECOM in AML by showing it largely acts direct as a transcriptional repressor to target specific key effectors, including CEBPA.^14^ Like all-trans retinoic acid in APL, a target within this gene network may possibly overcome chemoresistance within these high-risk AMLs that frequently relapse and have poor outcomes, leading to increased differentiation and chemosensitization. Future studies investigating the various targets of these gene network are necessary to identify therapeutic opportunities.

This study has several limitations. Our findings are based in AML cell lines and primary patient samples. Future studies incorporating animal models and more primary patient-derived material (e.g. patient-derived xenografts) will be important to validate these results. Additionally, studies aimed at investigating targets within this network and its chemosensitivity within pre-clinical models are needed to further characterize these therapeutic vulnerabilities for high-risk AMLs.

## Conclusion

We show that a *MECOM* gene regulatory network is associated with etoposide and doxorubicin resistance in AML human cell models, suggesting that chemotherapy resistance is not only mediated by cell state changes, but is also modified by transcriptional changes in leukemia stem cell-like populations. Additionally, this gene set is depleted in relapsed and refractory primary AML patient samples. Further study of the mechanisms underlying the observed chemotherapy resistance and ways to overcome it are desperately needed for the development of newer and more effective therapies for high-risk AML.

## Acknowledgements

We are grateful to members of the Sankaran laboratory. This work was supported by the Howard Hughes Medical Institute (to V.G.S.); National Institutes of Health grants R01DK103794, R01HL146500, R01CA265726, and R01CA292941 (to V.G.S.); the Gates Foundation (to V.G.S.); the Mathers Foundation (to V.G.S.); the Edward P. Evans Foundation (to V.G.S.); Blood Cancer United (to V.G.S.); the Alex’s Lemonade Stand Foundation (to V.G.S.); and a gift in memory of Jan Ellen Paradise, MD, to Boston Children’s Hospital (to V.G.S.). V.G.S. is an investigator of the Howard Hughes Medical Institute. This work was additionally supported by the American Society of Hematology (Physician-Scientist Fellowship and Hematology Opportunities for the Next Generation of Research Scientists award to S.B.S.).

## Funding Sources

This work was supported by the Howard Hughes Medical Institute (to V.G.S.); National Institutes of Health grants R01DK103794, R01HL146500, R01CA265726, and R01CA292941 (to V.G.S.); the Gates Foundation (to V.G.S.); the Mathers Foundation (to V.G.S.); the Edward P. Evans Foundation (to V.G.S.); Blood Cancer United (to V.G.S.); the Alex’s Lemonade Stand Foundation (to V.G.S.); and a gift in memory of Jan Ellen Paradise, MD, to Boston Children’s Hospital (to V.G.S.). V.G.S. is an investigator of the Howard Hughes Medical Institute. S.B.S. received support via the Physician-Scientist Fellowship and Hematology Opportunities for the Next Generation of Research Scientists awards from the American Society of Hematology.

## Conflict of Interest Disclosures

T.J.F. became an employee of 5AM Ventures following completion of these studies.

## Author Contributions

S.B.S., T.J.F, R.A.V, and V.G.S. conceptualized the study and devised the methodology; S.B.S., T.J.F., and R.A.V. performed studies; S.B.S., R.A.V., and V.G.S. wrote the original manuscript.

## Appendix: Supplemental Figures

**Supplemental Figure 1.**
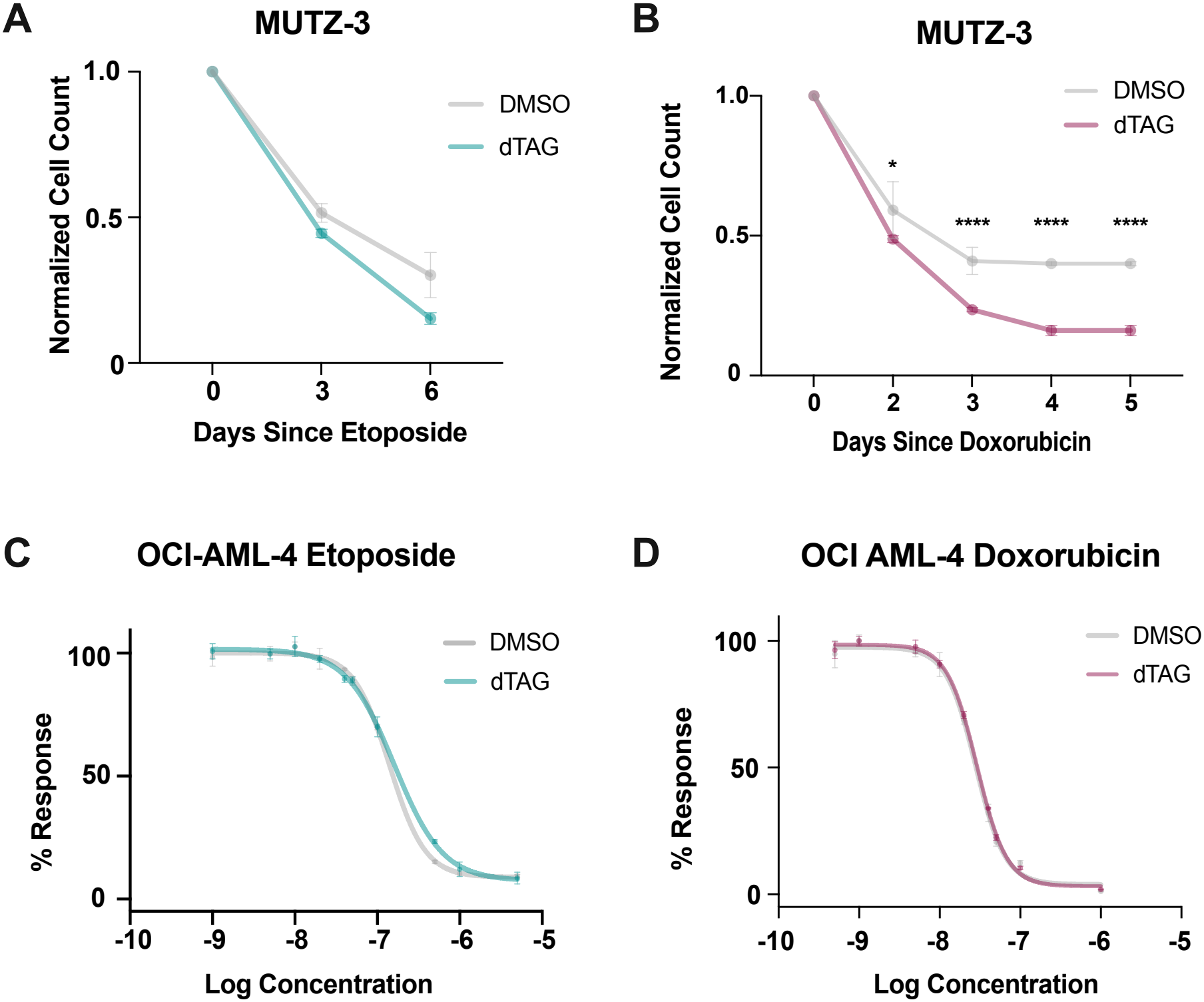
(**A-B.**) Normalized cell counts of MUTZ-3 cells treated with etoposide and doxorubicin (n=3, day 2 pval = 0.0137, day 3 pval = <0.0001, day 4 pval = <0.0001, day 5 pval = < 0.0001 as per two-way repeated-measures ANOVA with Geisser-Greenhouse correction followed by Sidak’s multiple comparisons test for post hoc pairwise comparisons (**C-D**). OCI-AML-4 cell viability curve after etoposide and doxorubicin treatment with 500 nM dTAG MECOM degradation or DMSO control (n=3).

**Supplemental Figure 2.**
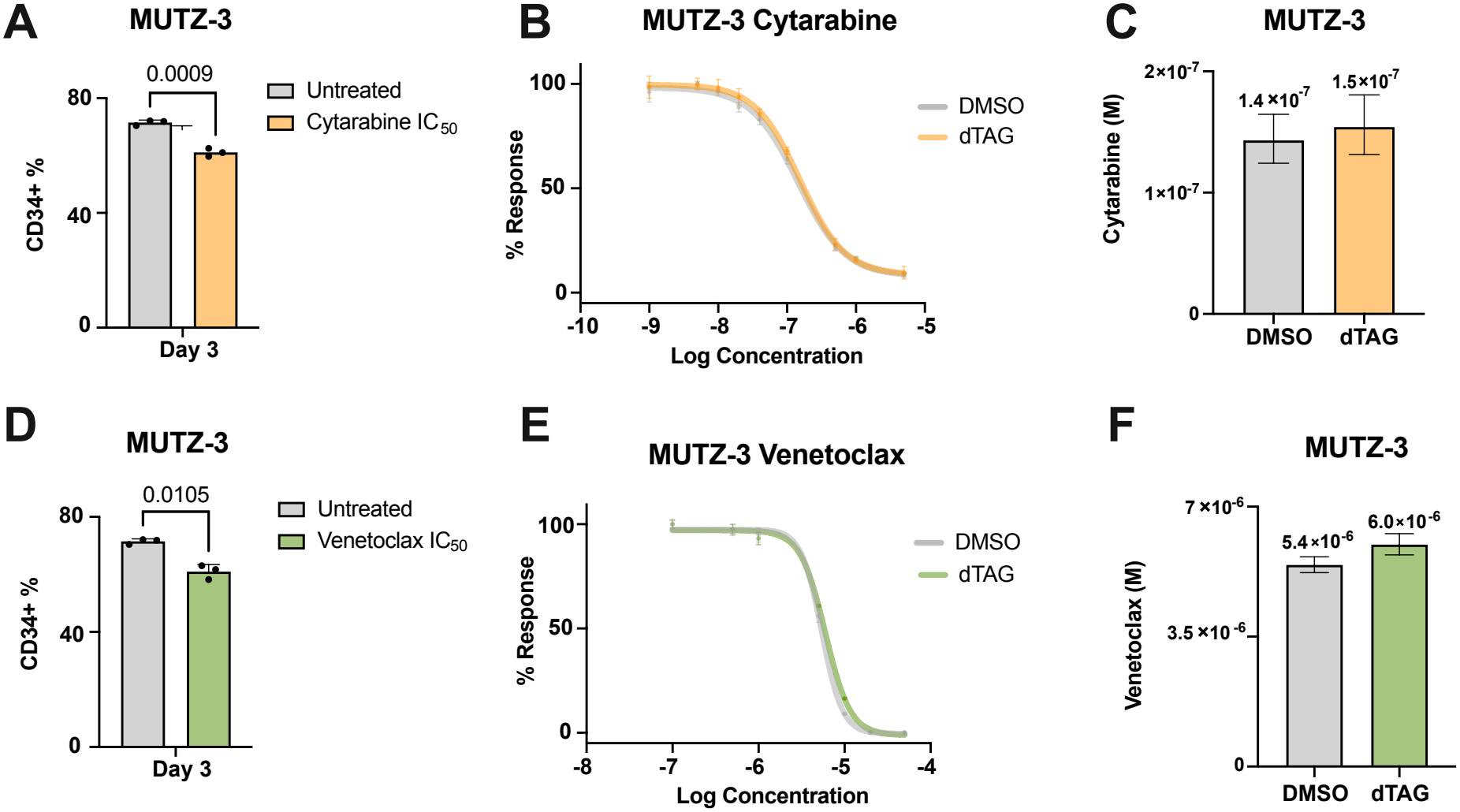
(**A.**) Proportion of CD34+ MUTZ-3 following 3 day treatment with cytarabine IC_50_ (n=3, pval= 0.0009, assessed with an unpaired two-tailed t-test with Welch’s correction) (**B-C.**) MUTZ-3 cell viability curve and IC_50_ values after cytarabine treatment with 500 nM dTAG MECOM degradation or DMSO control (n=3) (**D.**) Proportion of CD34+ MUTZ-3 treated following 3 day treatment with venetoclax IC_50_ (n=3, pval= 0.0105, assessed with an unpaired two-tailed t-test with Welch’s correction) (**E-F.**) MUTZ-3 cell viability curve and IC_50_ values after venetoclax treatment with 500 nM dTAG MECOM degradation or DMSO control (n=3).

**Supplemental Figure 3.**
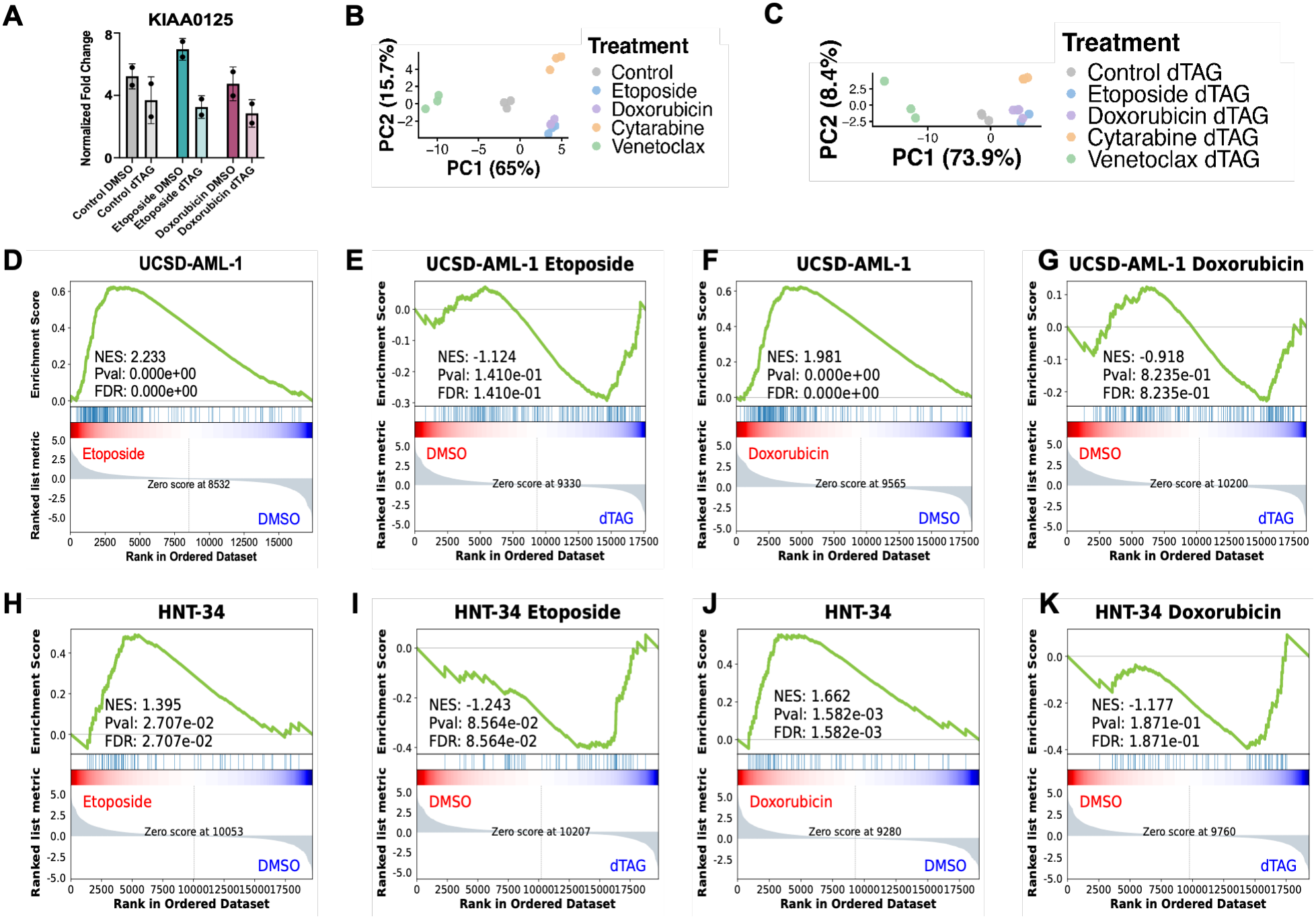
(**A.**) Expression of the HSC restricted gene KIAA0125 in MUTZ-3 following 24 hours of chemotherapy treatment and 24 hours of 500 nM dTAG or DMSO (n=2) (**B.**) PCA plot of MUTZ-3 bulk RNA sequencing following the indicated chemotherapy treatments (**C.**) PCA plot of MUTZ-3 bulk RNA sequencing following the indicated chemotherapy treatments with 500 nM dTAG (**D-E.**) GSEA plot of MECOM repressed genes in UCSD-AML-1 treated with etoposide with or without MECOM degradation (**F-G.**) GSEA plot of MECOM repressed genes in UCSD-AML-1 treated with doxorubicin with or without MECOM degradation (**H-I.**) GSEA plot of MECOM repressed genes in HNT-34 treated with etoposide with or without MECOM degradation (**J-K.**) GSEA plot of MECOM repressed genes in HNT-34 treated with doxorubicin with or without MECOM degradation.

**Supplemental Figure 4.**
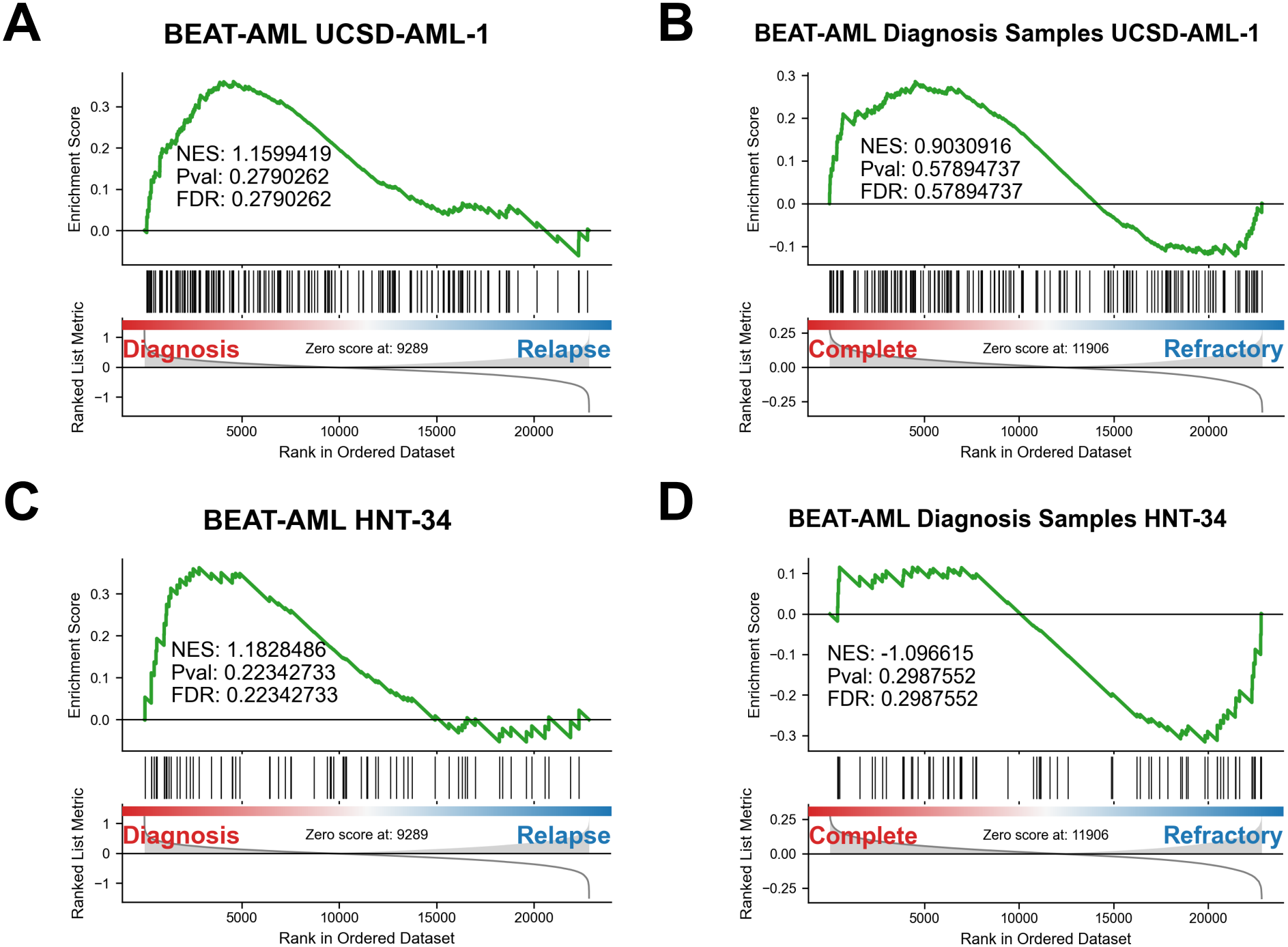
(**A.**) Gene set enrichment analysis of the MECOM repressed gene set determined experimentally in UCSD-AML-1 cells following MECOM degradation in BEAT-AML patient samples at diagnosis and relapse (**B.**) Gene set enrichment analysis of the MECOM repressed gene set determined experimentally in UCSD-AML-1 cells following MECOM degradation in BEAT-AML patient samples at diagnosis with complete and refractory response to induction treatment (**C.**) Gene set enrichment analysis of the MECOM repressed gene set determined experimentally in HNT-34 cells following MECOM degradation in BEAT-AML patient samples at diagnosis and relapse (**D.**) Gene set enrichment analysis of the MECOM repressed gene set determined experimentally in HNT-34 cells following MECOM degradation in BEAT-AML patient samples at diagnosis with complete and refractory response to induction treatment.

